# The neural extracellular matrix proteoglycan Brevican links cognitive flexibility and brain structure across human aging

**DOI:** 10.64898/2026.12.18.775113

**Authors:** Margarita Darna, Björn H. Schott, Hans-Gert Bernstein, Stepan Aleshin, Gusalija Behnisch, Constanze I. Seidenbecher, Anni Richter

## Abstract

Age-related restructuring of the brain’s Extracellular Matrix (ECM) has been implicated in cognitive decline, but the contribution of individual ECM components to human cognitive function remains poorly understood. Inspired by animal studies, we investigated associations of brevican (Bcan), a major ECM proteoglycan in the adult human brain and potential marker for the brain age gap, with cognitive flexibility (CFL) and structural brain integrity. In two healthy cohorts comprising 191 young and 220 older adults we examined associations between serum Bcan concentrations, CFL performance, and gray matter volume (GMV) in the dorsal anterior cingulate cortex (dACC), a key region for cognitive control, where we show Bcan expression in human *post mortem* slices. Older participants had poorer CFL performance, lower total GMV and lower serum Bcan concentrations. Serum Bcan levels were positively associated with CFL performance and with dACC GMV. An eQTL in the *BCAN* gene (rs2365715) was associated with lower serum Bcan and reduced *BCAN* expression in the ACC. Together, we provide converging evidence for peripheral Bcan levels as a proxy for CFL and ACC integrity in humans.

## Introduction

Brain aging is accompanied by molecular restructuring of the neural extracellular matrix (ECM), a specialized three-dimensional macromolecular network that surrounds and supports neurons, contributing to tissue homeostasis, neuronal plasticity, and cognitive function by regulating synaptic stabilization, ion buffering, and extracellular signaling^1^. In particular, the perineuronal nets (PNNs) – condensed ECM assemblies composed of chondroitin sulfate proteoglycans (e.g., lecticans such as brevican/Bcan), hyaluronan, link proteins, and tenascins, and formed around fast-spiking parvalbumin-expressing interneurons – are critical for network plasticity and excitation/inhibition balance^2,3^. Only recently, they were identified as potential regulators of higher cognitive abilities like cognitive flexibility (CFL) in rodents^4–7^. ECM density and composition are sensitive to neural activity in adulthood^8^, and their modulation involves disintegration processes initiated by matrix metalloproteases. While PNNs become denser and less flexible during aging^9,10^, sustained changes in neural activity can still trigger PNN remodeling and maintain cognitive plasticity^11,12^. The lectican Bcan is a component of PNNs and of the perisynaptic ECM. We demonstrated region-specific decline in soluble and synapse-associated forms of Bcan in aging and associated with Alzheimer’s disease (AD) progression in human brain samples^13^. While Bcan-deficient mice do not show marked differences in initial learning^14^, successful memory consolidation was accompanied by transient increases of Bcan levels in the murine cortex^15^.

Bcan was further put into focus by recent large-scale human proteomic and biomarker studies associating cerebrospinal fluid (CSF) and blood levels of neural ECM proteins with brain structure, aging, and cognitive readouts. Analyses of plasma proteins in healthy participants have shown Bcan to be positively associated with cross-sectional cognitive performance and magnetic resonance imaging (MRI) measures (i.e., total brain volume, cerebral white matter volume, and hippocampal volume), with partial mediation of protein-cognition associations by brain structure^16^. Harris et al.^17^ reported that among 90 CNS-related plasma proteins, Bcan exhibited one of the strongest positive associations with total brain, gray matter, and normal-appearing white matter volumes, a finding further corroborated by a recent study identifying serum levels of Bcan as correlates of increased volumes of limbic regions, such as frontal pole, insular cortex, hippocampus, and amygdala^18^. Whelan et al.^19^ demonstrated a positive association of Mini-Mental State Examination scores (MMSE^20^) with Bcan plasma levels, with lower Bcan levels in individuals with amyloid-positive Mild Cognitive Impairment, AD, or higher white matter hyperintensity burden^19,21^. Proteome-wide aging studies expand these observations: among thousands of proteins, plasma Bcan was identified as one of the strongest hits associated with the brain-age gap, linked to dementia, stroke, and motor function, with Mendelian-randomization analyses supporting a potential causal role^22^.

In the present study, inspired by animal studies showing that ECM/PNN perturbation alters flexibility-related behavior and by human findings indicating that Bcan levels track variation in brain structure and cognitive control processes, we searched for associations of circulating levels of Bcan with individual differences in brain morphometry and CFL in healthy young and older humans. Specifically, we hypothesized that higher circulating Bcan levels would be associated with better CFL, operationalized as performance gain in set-shifting and task-switching paradigms, and with greater total gray matter volume (GMV) and local GMV in the dorsal anterior cingulate cortex (dACC), a key midline region involved in cognitive control^23^. Furthermore, given the involvement of Bcan in age-related ECM remodeling, we examined in two independent deeply phenotyped healthy age cohorts whether circulating Bcan levels differed between young (18-35 years; N = 191) and older adults (51-85 years; N = 220) and whether their associations with CFL and dACC GMV were consistent across age groups. Finally, we investigated whether such associations could in part be explained by genetic variation in the *BCAN* gene, with the single nucleotide polymorphism (SNP) rs2365715 previously identified as an eQTL and genetic marker in several large-scale GWAS^24–26^.

## Results

### Demographic data

As previous large-scale biomarker studies had pointed to several lifestyle factors as potential covariates of peripheral levels of brain-borne proteins^27–29^, we first characterized our cohorts (young and older) concerning these factors. Cohort characteristics are displayed in Table S1. Older adults did not differ significantly from younger adults with respect to sex ratio or physical activity, but had significantly higher values for body mass index (BMI) and smoking. Measurement of Bcan serum levels revealed significantly lower concentrations in older compared to younger adults (*t*_(409)_ = 10.98, *p* < .001; Fig. 1a). With respect to possible covariates, Bcan serum levels in our cohorts were significantly negatively associated with BMI (younger: ρ = -0.31, *p* < .001; older: ρ = -0.17, *p* = .018; Fig. 1b&c) and higher in women compared to men in both age groups (younger: *t_(_*_143.15)_ = -3.41, *p* < .001; older: *t*_(185.25)_ = -2.16, *p* = .032). Additionally, in younger adults Bcan was significantly negatively associated with smoking (younger: ρ = -0.14, *p* = .049; older: ρ = -0.04, *p* = .518) and significantly positively associated with physical activity (younger: ρ = 0.15, *p* = .034; older: ρ = -0.03, *p* = .682). Notably, all these demographic factors were less influential or not significant in the older participants. Searching for sample effects, we noticed higher Bcan levels in older adults in the EEG compared to the MRI sample (younger: *t*_(165.18)_ = -0.59, *p* =.556; older: *t*_(182.46)_ = -2.73, *p* = .007). When controlling for the aforementioned covariates (i.e., sample, sex, BMI, smoking and physical activity), older adults still displayed lower Bcan concentrations than young adults (β = -0.19, SE = 0.02, *t*_(332)_= 8.53, *p* < .001).

**Fig. 1:**
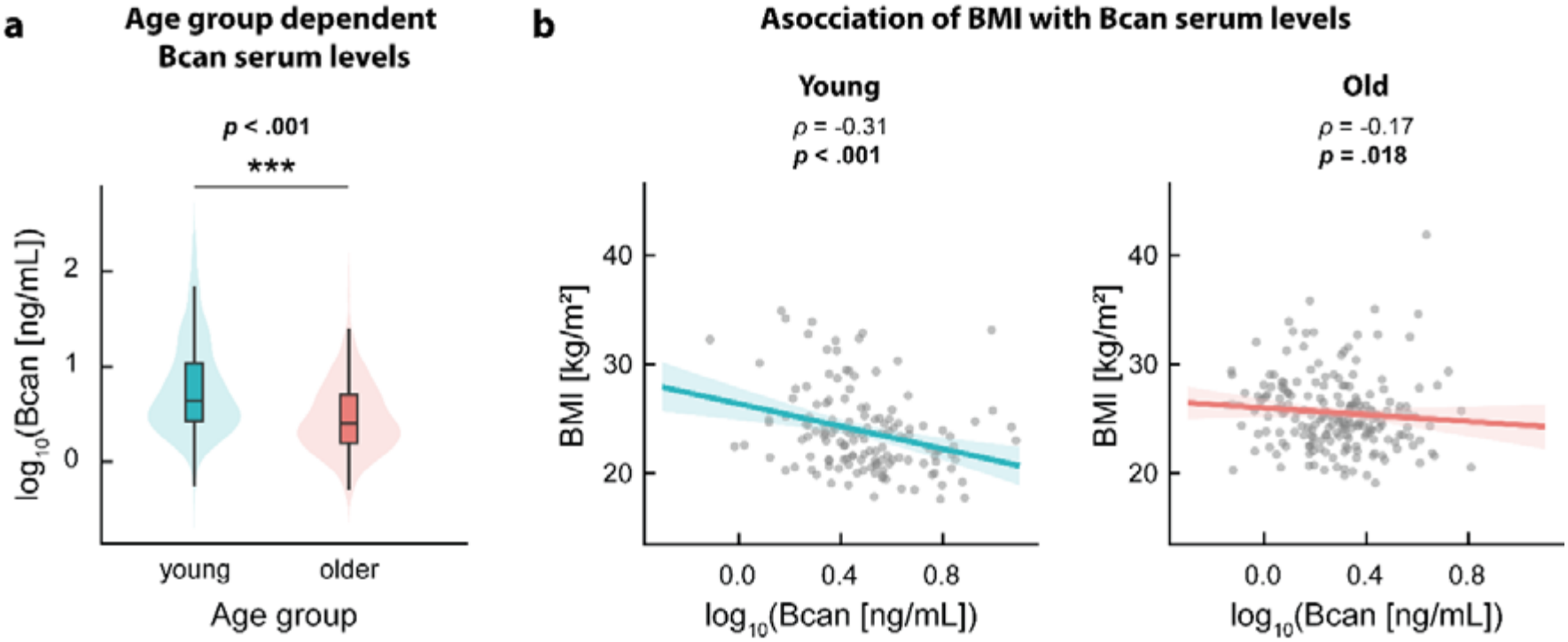
BCAN Serum levels are associated with age and BMI. **(a)** Older adults (N=220) display significantly lower Bcan serum levels compared to young adults (N=191). The box whiskers represent 1.5*interquartile range (IQR). **(b)** Bcan serum levels are significantly associated with BMI in the young (N=142, left) and in the older adults (N=202, right). Shaded areas represent 95% confidence intervals.

### Bcan Serum levels are positively associated with task-switching

To study CFL, we employed two different tasks. In our task-switching experiment 334 participants (137 young and 197 older) were analyzed. As hypothesized, older adults showed significantly higher error rates (*t*_(278,09)_ = 17.95, *p* < .001) and longer reaction times (RT; *t*_(264.89)_ = 6.44, *p* < .001) than younger adults.

Serum levels of Bcan were significantly positively associated with the global performance z-score in the task-switching paradigm in both age groups (younger: r_(135)_ = 0.22, *p* = .011; older: r_(195)_ = 0.15, *p* = .041; Fig. 2a). To address if the observed associations reflect general task-processing speed, we used the RTs in trials without tone of the alertness task as covariate in a linear model and confirmed the significant association in the younger (β = 1.54, SE = 0.61, *t*_(132)_ = 2.52, *p* = .013) and in the older age group (β = 1.29, SE = 0.58, *t*_(194)_ = 2.23, *p* = .027). Using sample (EEG or MRI), age, sex, BMI, smoking and physical activity as covariates in a linear model, and correcting for multiple comparisons, the significant association persisted in the younger (β = 1.67, SE = 0.70, *t*_(125)_ = 2.40, *p* = .018, *p_adj_*= .036; Fig. 2a), but not in the older age group (β = 0.60, SE = 0.60, *t*_(184)_ = 1.01, *p* = .315, *p_adj_* = .315).

**Fig. 2:**
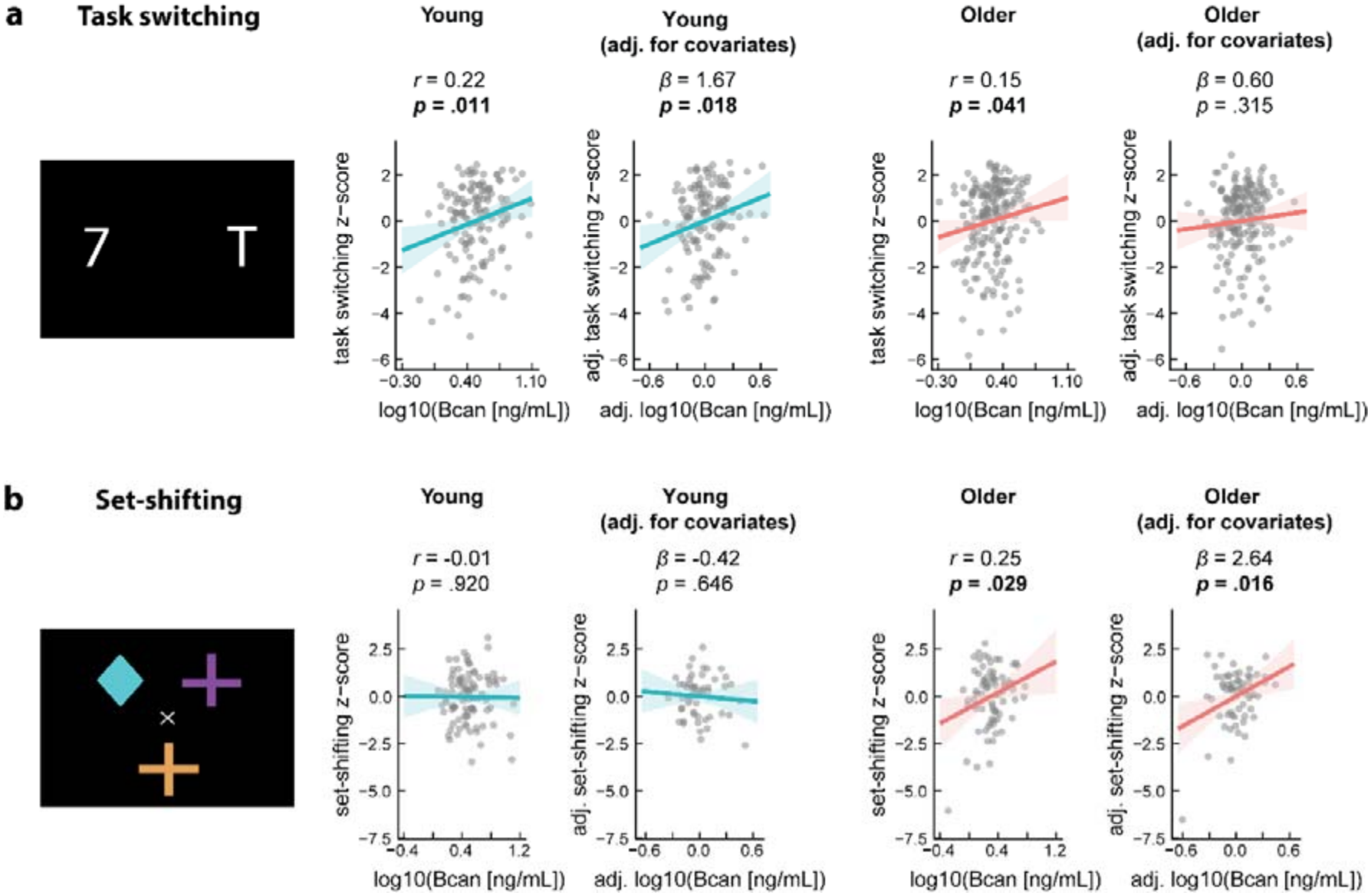
Bcan serum levels are positively associated with cognitive flexibility in two different tasks. **(a)** Left: task switching schematic. Middle: Younger adults (N=137) displayed a significant positive relationship between Bcan and the task-switching z-score before and after (adj.) inclusion of covariates. Older adults (right; N=197) showed a significant positive relationship between Bcan and the task-switching z-score before inclusion of covariates (adj.). **(b)** Left: schematic of the set-shifting task. Middle: Younger adults (N=92) did not display a significant association between set-shifting z-score and Bcan. Older adults (right; N=75) displayed a significant positive relationship between Bcan and the set-shifting z-score before and after the inclusion of covariates. Shaded areas represent 95% confidence intervals. adj.= adjusted for covariates.

### Bcan serum levels are positively associated with set-shifting in older participants

In the intra- and extra-dimensional set shifting task, 167 participants (92 young and 75 older) were analyzed. As expected from our previous study^30^, older adults showed lower error rates (*t*_(132,23)_ = -6.89, *p* < .001) but longer RTs (*t*_(96.53)_ = 4.81, *p* < .001) and higher RT IQRs (*t*_(118.64)_ = 2.25, *p* = .026) during set-shifting than younger adults.

We observed specifically in the older age group a significantly positive association of Bcan serum levels and the global performance z-score during set-shifting (older: r_(90)_ = 0.25, *p* = .029; younger: *p* = .920; Fig. 2b), that remained robust using age, sex, BMI, smoking and physical activity as covariates in a linear model, and correcting for multiple comparisons (β = 2.64, SE = 1.06, *t*_(52)_ = 2.49, *p* = .016, *p_adj_* = .032).

### Bcan serum levels are positively associated with dACC GMV

To relate our behavioral findings to brain structures implicated in CFL, we performed correlation analyses with GMV in our MRI sample. As expected, we observed lower total GMV measures in older adults (adjusted for individual total intracranial volume/TIV; *t*_(182.05)_ = 6.90; *p* < 0.001). In the older group, Bcan serum levels were positively associated with total GMV (r_(126)_ = 0.27, *p* = .002; Fig. 3a). This effect remained robust after inclusion of covariates (β = 2.39, SE = 0.90, *t*_(116)_ = 2.66, *p* = .009). Furthermore, we examined associations between task-switching performance and GMV in the dACC, a key midline region involved in cognitive control ^23^, revealing a significant correlation in older adults (x,y,z = 10,17,45; *t*_(121)_ = 3.51; *p* = .022; family-wise error (FWE)-corrected for ROI volume). Moreover, Bcan serum levels were positively associated with local GMV in the dACC in both age groups (younger: x,y,z = −8,24,43; *t*_(76)_ = 3.26; *p* = .046; older: x,y,z = −9,18,42; *t*_(125)_ = 3.57; *p* = .018; FWE-corrected for ROI volume; Fig. 3b).

**Fig. 3:**
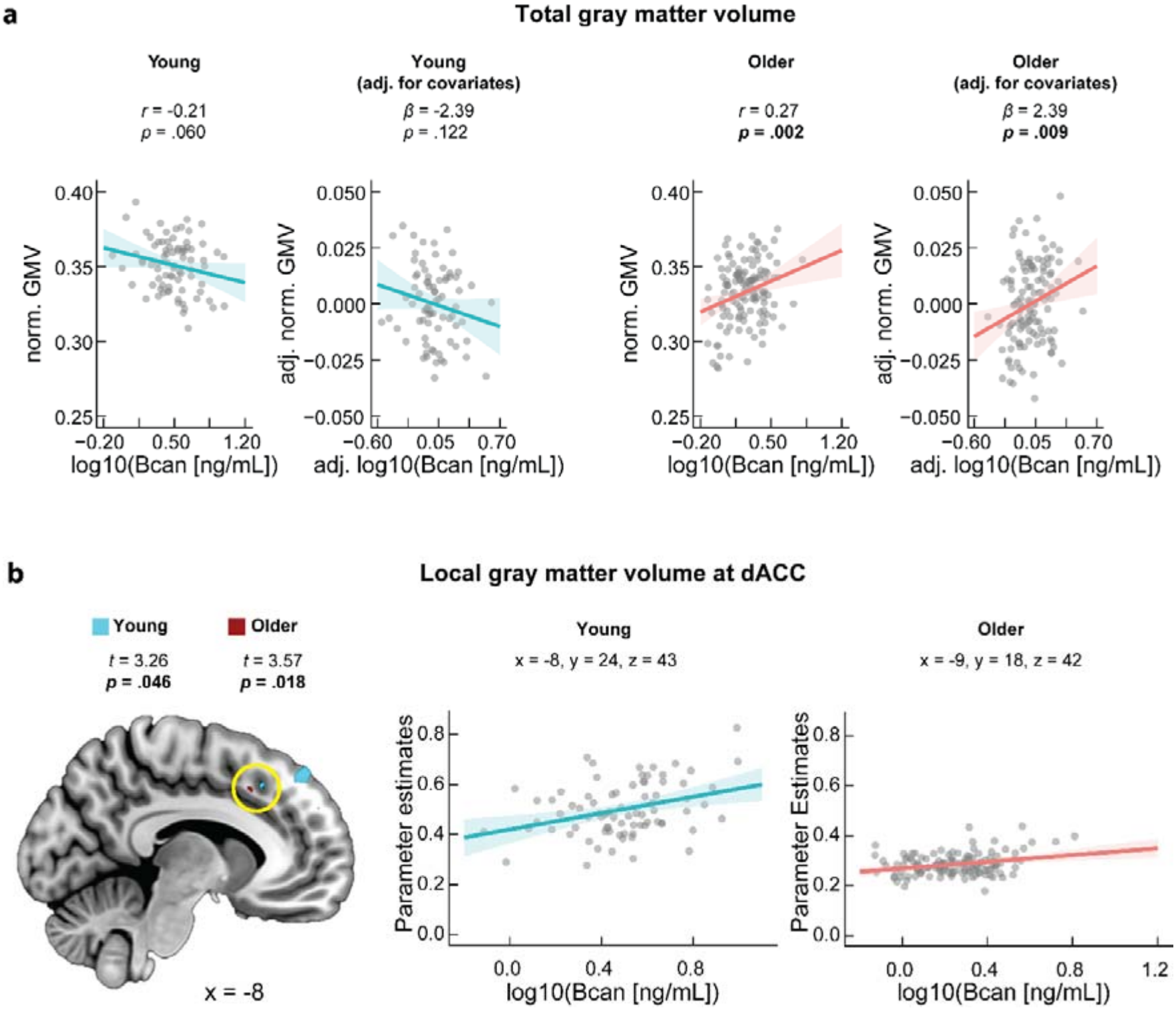
Bcan serum concentrations correlate with Gray Matter Volume (GMV). **(a)** While younger adults (left) show no significant association with normalized total GMV, older adults (right) displayed a significant positive association with normalized total GMV. **(b)** Young (blue; N=79) and older (red; N=128) adults displayed significantly positive associations with dorsal anterior cingulate (dACC) GMV. Shaded areas represent 95% confidence intervals. norm. = normalized for total intracranial volume (TIV); adj.= adjusted for covariates.

As the presence and distribution of Bcan immunoreactivity in the human dACC had not been published before, we performed an exploratory immunohistochemical analysis in *post mortem* brain tissue. We found immunosignals enriched at the surface of a subset of large neurons – but absent from von Economo neurons – with strong immunoreactivity along neurites and in the neuropil areas (Fig. 4a, b). This pattern is in agreement with GTEx data showing Bcan expression levels across brain regions, with the ACC (BA24) being one of the most highly expressing areas (Fig. 4c & Suppl. Fig. S3; https://www.gtexportal.org/home/gene/BCAN). Interestingly, we also detected some Bcan immunolabel associated with blood vessels (Fig. 4a&b) with enclosed blood cells being free of immunoreactivity. Although not yet systematically investigated, this perivascular staining could be an indicator for transport of Bcan from the brain parenchyma to the blood stream.

**Fig. 4:**
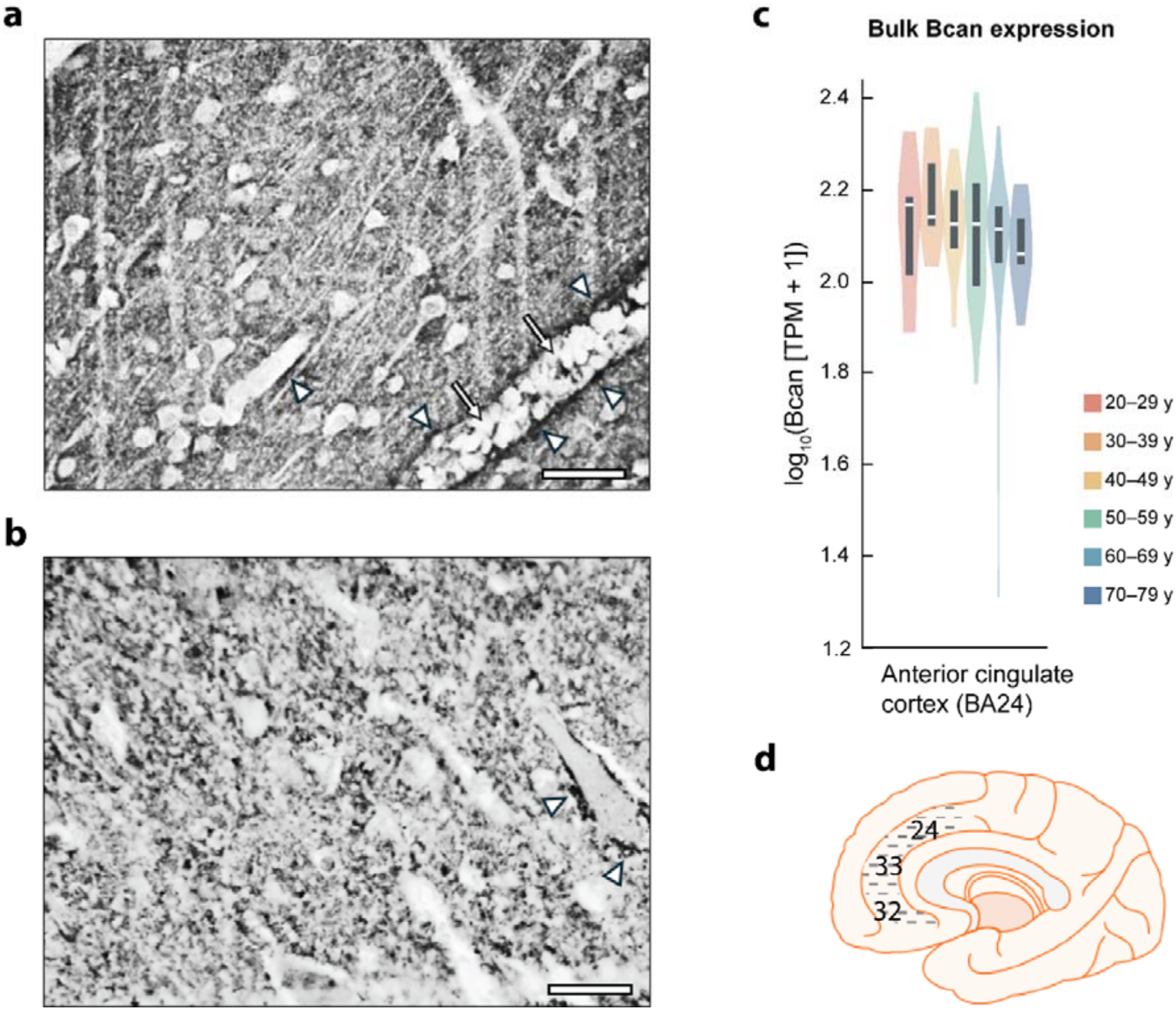
Bcan expression in the human Anterior Cingulate Cortex (ACC). (a)(b): Immunodetection of Bcan in layer IV of the human dACC. **(a)** case 1: Neuropil stood out by strong immunolabeling. Somata of pyramidal cells and interneurons were devoid of Bcan immunoreactivity. Arrowheads point to immunopositive blood vessels. Note that blood cells enclosed in the large vessel (arrows) were immunonegative. **(b)** case 2: Intense immunostaining of the neuropil was observed, again with some perivascular immunolabel (arrowheads). Scale bars: 125µm **(a)** and 56µm **(b)**. **(c)** Bulk tissue gene expression data for Bcan confirm high expression in the human ACC (BA24) across age. TPM = Transcripts Per Million. (Data Source: GTEx Analysis Release V11 (dbGaP Accession phs000424.v11.p2) https://www.gtexportal.org/home/gene/BCAN). Box plots are shown as median and 25^th^ and 75^th^ percentiles. **(d)** Schematic illustration of the ACC Brodmann Areas (BA) 24, 32, and 33 in the human brain.

### The *BCAN* SNP rs2365715 is associated with Bcan serum levels, Bcan expression in the ACC, and dACC GMV

As previous large-scale GWAS of cognitive and structural brain phenotypes have identified an SNP within the *BCAN* gene ^24–26^, we genotyped our subjects for this SNP rs2365715. 59 out of 411 individuals were homozygous for the rare G allele, 215 were heterozygous, and 137 were A homozygous. Genotype distribution did not deviate from Hardy–Weinberg equilibrium (χ^2^ = 2.99; *p* = .083). Across both age groups, the G-allele count (0, 1, 2) was significantly negatively correlated with Bcan serum levels (r_(409)_ = -0.13, *t*_(409)_ = -2.58, *p* = .010; Fig. 5a). This effect remained robust after inclusion of covariates (β = -0.04, SE = 0.02, *t*_(331)_ = -2.41, *p* = .017). In young adults, G-allele count correlated significantly negatively with local GMV in dACC (x,y,z = −8,30,34; *t*_(1,76)_ = 3.27; *p* = .045; FWE-corrected for ROI volume; Fig. 5b).

**Fig. 5:**
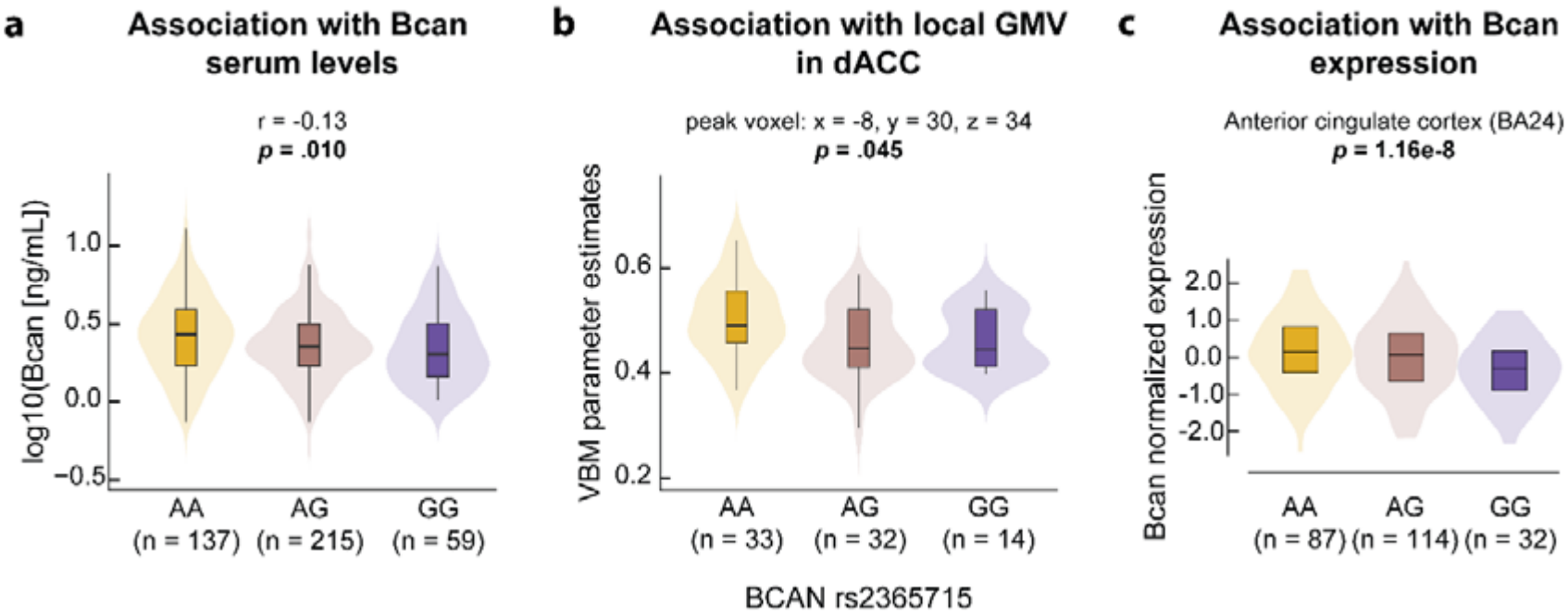
Associations between the *BCAN* SNP, Bcan serum levels, dACC volume and Bcan expression. **(a)** The *BCAN* rs2365715 G-allele count was significantly negatively correlated with Bcan serum levels. **(b)** In young individuals, this *BCAN* SNP G-allele count was significantly negatively correlated with local GMV in the dACC. **(c)** The presence of the G allele in rs2365715 was associated with lower Bcan expression in the ACC (data from GTEx Portal https://gtexportal.org/home/snp/chr1_156645322_A_G_b38). Box plots are shown as median and 25^th^ and 75^th^ percentiles. The box whiskers represent 1.5*interquartile range (IQR). SNP = single nucleotide polymorphism; GMV = gray matter volume; dACC = dorsal anterior cingulate cortex.

To further investigate a potential link of the *BCAN* SNP with Bcan expression in ACC brain tissue, we performed an eQTL analysis for gene expression in the Genotype-Tissue Expression Portal (GTEx V10; accession number phs000424.v10.p2; on 17/09/2026) and found the G allele to be associated with lower Bcan expression in ACC in a gene-dose-dependent manner (normalized effect size = -0.16, *p* = 1.16e^-8^; Fig. 5c).

## Discussion

In this study, we could confirm our hypothesis of Bcan serum concentrations as peripheral correlates of CFL measures in healthy younger and older adults. Moreover, we identified age as a major factor influencing Bcan serum level variability and evaluated demographic and life-style factors as further covariates. Importantly, we could demonstrate an association with gray matter volume of the dACC, a structure highly expressing Bcan, in both younger and older brains. Additionally, we introduced the *BCAN* SNP rs2365715 as a genetic determinant of BCAN serum levels, Bcan expression in the ACC, and of dACC GMV.

### Circulating Bcan levels as a proxy for brain fitness upon aging?

Our finding of lower Bcan serum concentrations in older compared to young healthy adults adds to recent studies reporting age-related differences in neural ECM components in the brain and in circulating biofluids. Two rich datasets showing plasma proteome changes across the human lifespan demonstrated decreasing levels of Bcan with increasing age^22,31^, and a very recent study confirms this age-related decline in a smaller sample of patients with alcohol use disorder^32^. In *post mortem* human brain samples, we previously observed a decrease of Bcan levels in the hippocampus from middle to old age^13^, and an RNA-Seq study in *post mortem* frontal lobe tissue of 56 human donors assigned Bcan transcripts to a module negatively correlated with age^33^. Thus, the observed reduction of circulating Bcan may be indicative of age-related gradual changes in ECM composition and potentially PNN density in the brain^10^. Importantly, the samples investigated here were comparably healthy for their age – reflecting our strict inclusion criteria – and none of the aforementioned studies reported a clear-cut association with a specific pathology. Moreover, the age effect was still evident when controlling for lifestyle factors like BMI, smoking and physical activity. It is thus likely that reduced peripheral Bcan levels actually reflect an effect of (normal) aging itself rather than age-associated pathological changes.

It must be cautioned, though, that plasma or serum measures likely capture a systems-level signal integrating neural ECM biosynthesis and turnover rates as well as filtering and clearance from the brain parenchyma into the blood, and renal clearance function, rather than a one-to-one proxy of regional ECM architecture^19,34^.

### Associations with CFL

In two independent cohorts (younger and older participants), we identified associations of circulating Bcan levels with measures of CFL. The associations were observed across two distinct tasks, suggesting that the observed associations are not restricted to one specific behavioral paradigm but rather generalize to tasks that require CFL, such as task-switching and set-shifting. Our study therefore complements large-scale studies that report an association between circulating ECM proteins and general cognitive outcomes (e.g.^16,17^) and extends those findings by demonstrating a specific association of a neural ECM proxy with CFL, which has previously been investigated in animals only^4–6^.

### Brain structural associations

In this study, Bcan serum levels were found to be associated with GMV in the medial frontal dACC, a region that has been previously associated with CFL performance^35^.

According to expression data available from the GTEx portal and the Allen Brain Atlas, Bcan is generally widely expressed throughout the adult human brain, including cortical areas and in particular the ACC. In this study, we could corroborate these data with immunohistochemical evidence from *post mortem* human brain tissue. A multi-omics study of single-nucleus gene expression profiling of the ACC in humans and macaque monkeys identified the *BCAN* gene as a marker gene for a specific cell cluster (oligodendrocyte precursor cells) in this brain region^36^, supporting our hypothesis that circulating neural ECM proxies may, at least in part, reflect aspects of brain structural integrity in cortical areas. This is in accordance with structural MRI data showing smaller cortical volumes in *Brevican-Neurocan*-double deficient mice (Nebel, J., S.A., Jia, S., Montenegro, C., Helbing, C., Menegatou, M., Pielot, R., Stork, O., Fendt, M., A.R., Angenstein, F., Gundelfinger, E.D., Dityatev, A. and C.I.S., manuscript in preparation) and also with a general association of higher plasma levels of Bcan with larger human brain volumes^17^.

The functional consequences of this structural correlate of higher peripheral Bcan levels are yet unclear. When analyzing the electroencephalography (EEG) data measured during our set-shifting experiment, we found no link to theta power modulations. Thus, it remains unclear if and how neuronal synchronization upon CFL may be modulated by the ECM in humans.

### Nature or nurture? Genetic versus life-style effects on Bcan blood levels

Which factors control serum concentrations of Bcan and potentially also of further brain-borne ECM components? Next to chronological age, we identified unhealthy lifestyle factors such as smoking^29^, higher BMI^27,37^, and less physical activity^28^ as negative cofactors and confirmed the negative association between the SNP rs2365715 G allele and Bcan serum levels described earlier^25^. As Bcan expression levels in the brain do not drop strongly upon aging (Fig. 4c and Suppl. Fig. S3; also see^38^), the genetic and lifestyle factors probably affect at least in part transport processes of the proteoglycan through the blood-brain barrier, making it an interesting proxy for functional health of CNS vasculature^39^. A summary of major associations of Bcan serum levels and CFL with further factors investigated is given in Fig. 6. The fact that positive correlations between serum Bcan levels and set-shifting performance as well as total GMV were restricted to older adults may reflect increasing relevance of biological aging processes for individual differences in maintaining cognition and structural brain integrity, potentially allowing associations with peripheral markers such as serum Bcan to become more evident in older age.

**Fig. 6:**
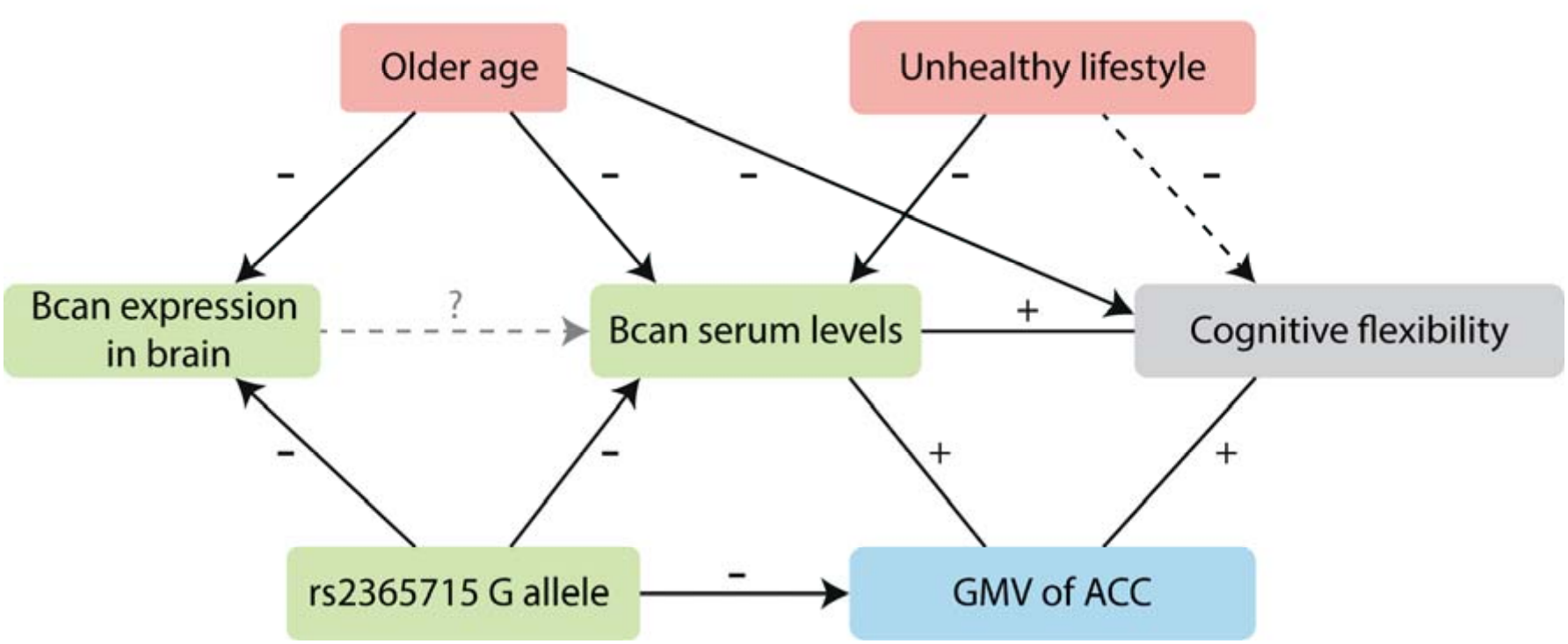
Schematic overview of major associations between investigated factors. Solid lines indicate associations observed in the present study, whereas dotted lines represent associations based on previous literature. The signs (+/-) distinguish between positive and negative associations. Unhealthy lifestyle-related variables include higher BMI, smoking and less physical activity. Their negative association with cognitive flexibility had been shown before^40–42^. A relationship between Bcan expression in the brain and Bcan serum levels has not been shown so far. GMV = gray matter volume, ACC = anterior cingulate cortex.

### Limitations and outlook

Several limitations should be considered when interpreting the present findings. First, the mechanistic link between serum Bcan and the local neural ECM composition and integrity is yet to be clarified. Consequently, the observed associations should be interpreted as reflecting biologically meaningful variation in ECM-related processes at a broader, systemic, level, rather than direct measures of local perisynaptic or perineuronal net structure. It is therefore advisable to develop methods that estimate the neural ECM integrity in humans in a non-invasive manner, using for example free-water diffusion tensor imaging^43^ or Quantitative Susceptibility Mapping^44^.

Additionally, the cross-sectional design of the present study precludes causal inferences regarding the directionality of associations between ECM markers, brain structure and CFL. While converging genetic, animal, and proteomic evidence supports a functional role of ECM remodeling in cognitive control and aging, longitudinal and interventional studies will be required to determine whether changes in circulating ECM markers precede, accompany, or follow alterations in neural and cognitive function.

Finally, although age-group comparisons were motivated by prior evidence for age-related alterations in ECM composition, the present age range does not capture the full lifespan trajectory. Future work combining longitudinal designs with multimodal biomarkers will be necessary to refine the temporal and mechanistic specificity of ECM-related markers across aging.

Such knowledge may have important clinical implications, as several pharmacological interventions have been shown to modulate the brain ECM^1,45,46^. A better understanding of the role of the neural ECM in cognitive processes and its mechanisms of action could provide new insights into how changes in ECM integrity contribute to cognitive dysfunction in older age and, in the long term, potentially identify novel targets for therapeutic intervention.

## Methods

### Participants

Participant data were obtained from two previously published deeply phenotyped samples of healthy individuals enrolled according to rigorous inclusion/exclusion criteria:

1. An MRI sample^47^ with 259 healthy adults, for 214 of which Bcan serum data were available. Serum levels were log10-transformed and participants classified as outliers in their respective age group were excluded based on the interquartile range (IQR; x > 3^rd^ quartile + 1.5* IQR; 4 young and 3 older participants) leaving 207 participants for analysis, including 79 young (34 male, 45 female, mean age 24.43 ± 4.21 years) and 128 older (48 male, 80 female, mean age 64.20 ± 7.04 years) adults.
2. An EEG sample^30,48^ with 227 healthy adults of which for 222 participants Bcan serum data were available. Serum levels were log10-transformed and after outlier removal (6 young and 7 older participants) 209 participants could be analyzed, including 113 young (39 male, 74 female, mean age 24.29 ± 4.15 years) and 96 older (47 male, 49 female, mean age 69.52 ± 6.58 years) adults.

Five participants had been enrolled in both samples and therefore completed some tasks twice and/or provided serum samples at two different time points. To avoid duplicate observations, only data from each participant’s first participation (i.e., the MRI study) were retained for analyses, involving neuropsychological performance and serum lectican levels. For each analysis, the maximum available dataset was used, with each participant contributing only one observation per measure (Fig. S1).

According to self-report, all 411 participants were right-handed, had fluent German language skills and did not take any neurological or psychiatric medication. A standardized neuropsychiatric interview was used to exclude present or past mental disorder, including alcohol or drug dependence. Participants were recruited via flyers at the local universities (mainly young participants), advertisements in local newspapers (mainly older participants) and during public outreach events of the institute. All participants gave written informed consent in accordance with the Declaration of Helsinki (World Medical Association, 2013) and received financial compensation for participation. The study was approved by the Ethics Committee of the Faculty of Medicine at the Otto von Guericke University of Magdeburg.

### Quantification of Bcan serum levels

Serum Bcan concentrations were measured using commercial enzyme-linked immunosorbent assay (ELISA) kits (ELH-Bcan-1; RayBiotech, Norcross, GA, USA), according to the manufacturer’s instructions and as described previously^49^. Serum samples were diluted 1:4 for Bcan measurements. Samples were analyzed in duplicate, and optical density was measured at 450 nm with background correction at 650 nm. Analyses were performed with log10 transformed Bcan serum levels.

### Genotyping

To investigate a possible link between Bcan serum levels and Bcan expression in the brain, we used the *BCAN* SNP rs2365715 as possible genetic marker ^24–26^. The SNP has two alleles, A and G, with the G allele being less frequent. Genomic DNA was extracted from EDTA-anticoagulated venous whole blood using the KingFischer Duo automated DNA extraction system (Thermo Fischer Scientific) according to the manufacturer’s protocol. Genotyping of *BCAN* rs2365715 was performed using PCR followed by allele-specific restriction analysis. The DNA fragments containing the respective polymorphisms were amplified using standard PCR methods: We used the primers *BCAN-f* (5’- CTG GAT AGA GGC CAG ACT GGC AGA GAC- 3’) and *BCAN-r* (5’- CTC CTA GAC CGA ACG CAA GTA AGC AC - 3’). Allele-specific restriction cutting of the A allele was performed with BseBI (Jena Bioscience), resulting in two fragments for A (85 bp + 167 bp) and one for G (252 bp). The obtained fragments were separated on Midori-green-stained agarose gels and visualized under UV light (detailed genotyping protocol available upon request).

To assess whether the number of G alleles was associated with Bcan serum levels, we first performed a Pearson correlation analysis with both age groups together in which the *BCAN* genotype was coded according to the number of G alleles (0, 1, or 2). To examine this association while controlling for covariates, we fitted a multiple linear-regression model with serum levels as dependent variable. Sample (MRI vs. EEG), age, sex, BMI, smoking and physical activity were included as covariates. Statistical inference was based on the regression coefficient β, the estimated SE, its corresponding *t*-statistic and two-tailed *p*-values.

### Immunohistochemistry

Human brain samples were from the Magdeburg Brain Collection. Sampling of the human brain material and asservation were done in accordance with the Declaration of Helsinki (1984), German law and approval by the local Ethics commission. Bcan was immunolocalized in the brains of two individuals without neurological or psychiatric disorders (case 1: female, aged 56 years; case 2: male, aged 57 years). Tissue preparation was performed as previously described^50^. Brain tissue was processed for histochemical analyses in a standard manner, including immersion fixation in 8% phosphate-buffered formaldehyde for 2 months, embedding in paraplast, and cutting with a microtome (whole brain sections, 20 mm). To immunolocalize Bcan, we first carried out antigen demasking of the dewaxed sections by boiling for 4 min in 10 mM citrate buffer (pH 6.0). After preincubating sections with methanol/H_2_O_2_, a custom-made rabbit polyclonal antibody raised against rat Bcan (aa 217 – 651^51,52^) which was knockout-tested and shown to work in human samples^53^, was employed at a working dilution of 1:100 in phosphate-buffered saline. Nickel-enhanced avidin-biotin detection was performed as described^50^.

### Task-switching

CFL during task switching was assessed using custom code written in Presentation (Neurobehavioral Systems, www.neurobs.com). Participants performed a task-switching paradigm similar to the flexibility subtest from the Test of Attentional performance (TAP^54^). A letter and a number were presented simultaneously on the screen right and left of a fixation point. From trial to trial the target alternated between letter and number. Participants were instructed to indicate the side of the target via button press as fast as possible.

Bcan and behavioral data were available for 337 participants. Extracted performance measures were RT for correct responses and the percentage of errors. We excluded three participants as extreme behavioral outliers of their respective age group (3^rd^ quartile + 3*IQR; Tukey, 1977; 1 young and 2 older participants), resulting in a final sample size of 334 participants (137 younger and 197 older). We quantified global task performance by computing performance z-scores (z_perf=-(z_error_+z_RT_);^30,48^).

To examine the association between serum levels and task-switching we performed a Pearson correlation analysis separately for each age group. To examine the association between serum levels and task-switching while controlling for covariates, a multiple linear-regression model was fitted with performance z-score as the dependent variable and serum level as predictor of interest for each age group separately. Sample (MRI vs. EEG), age, sex, BMI, smoking and physical activity were included as covariates. Statistical inference was based on the regression coefficient β, the estimated SE, its corresponding *t*-statistic and two-tailed *p*-values.

### Set-shifting

The intra-dimensional/extra-dimensional set-shifting task (IDED) was done exclusively in the EEG sample using the MATLAB Psychtoolbox^55–57^ while measuring the EEG. In short, the paradigm contained trials, in which the participants were asked to identify a stimulus that matches a target either by color or shape. From trial to trial, the matching rule either remained identical (i.e. repeat trials), or changed within or across dimensions, resulting in ID (intradimensional) or ED (extradimensional) shifts, respectively. As many more repeat trials occurred compared to shifting trials, only the second repetition after a shift trial was evaluated.

Bcan levels and behavioral data were available for 170 participants. We excluded three participants as extreme behavioral outliers of their respective age group (2 young and 1 older participants), resulting in a final sample size of 167 participants (92 young and 75 older).

The extracted performance measures were error rates, mean RT, and RT IQR of correct responses. As we were specifically interested in set-shifting performance, we did not evaluate the raw performance scores of all three conditions, but calculated difference scores from repeat, and again calculated z-scores (z_perf=-(z_error_+z_RT_+z__IQR_RT_)^30^) that were averaged for ID and ED shifts resulting in one score per participant.

To examine the association between serum levels and set-shifting we calculated Pearson’s correlations separately for both age groups. To control for possible covariates, we fitted a multiple linear-regression model with performance z-score in the IDED as dependent variable, separately for each age group. Age, sex, BMI, smoking and physical activity were included as covariates. Statistical inference was based β, SE, its corresponding *t*-statistic and two-tailed *p*-values.

### Other neuropsychological tests

To test for specificity of effects for CFL, we also performed other cognitive tests including an adapted version of the Verbal Learning and Memory Test (VLMT^58^), the logical memory subtest from the German version of Wechsler Memory Scale (WMS^59^), an alertness task^54^, a flanker task^60^ and an n-back paradigm^61^. In none of those tasks that did not involve a high degree of CFL we found significant associations with serum Bcan levels (when corrected for multiple testing and covariates). We show the results for completeness and transparency in the supplement (Table S2).

### Magnetic Resonance Imaging

Structural MRI data (T1-weighted MPRAGE images: TR = 2.5 s, TE = 4.37 ms, flip-α = 7°; 192 slices, 256 x 256 in-plane resolution, voxel size = 1 x 1 x 1 mm) was acquired on two Siemens 3T MR tomographs (Siemens Verio: 58 young, 83 older; Siemens Skyra: 48 young, 70 older). Voxel-based morphometry (VBM) analyses were conducted to examine morphological differences of local GMV employing CAT12 using the T1-weighted MPRAGE images. Data processing and analysis were performed as described previously^47^. Shortly, images were segmented into gray matter, white matter and cerebrospinal fluid-filled spaces using the segmentation algorithm provided by CAT12. Segmented gray matter images were normalized to the SPM12 DARTEL template, employing a Jacobian modulation and keeping the spatial resolution at an isotropic voxel size of 1 mm^3^. Normalized gray matter maps were smoothed with an isotropic Gaussian kernel of 6 mm at full width at half maximum (FWHM). Statistical analysis was performed separately for the two age groups using a regression model that included total intracranial volume and lectican serum levels as covariates. For genotype analysis, G allele count (0, 1, 2) was added instead of serum levels. Voxels outside the brain were excluded by employing threshold masking (relative threshold: 0.2^62^). Because of our strong a priori hypotheses regarding brain regions previously implicated in CFL statistical inference was restricted to the dACC as predefined region of interest (ROI) using small volume correction in SPM. The dACC ROI was generated using a previously described literature-based probabilistic approach^63,64^ (Fig. S2). An initial cluster-forming threshold of *p* < .001 (uncorrected) was applied. Statistical significance was assessed at the voxel level using FWE correction within the respective ROI, with a significance threshold of *p* < .05 (FWE-corrected). Coordinates are given in MNI space. For visualization purposes, activations were superimposed onto the MNItemplate provided by MRIcron (http://www.mccauslandcenter.sc.edu/mricro/mricron/). EEG data were additionally acquired; details of the EEG acquisition and analyses are provided in the Supplementary Methods.

## Statistical analysis

Data were analyzed using MATLAB (2016b, 2025b) and RStudio R Version 4.6.0 (R Core Team 2022, R Studio Team, 2020). In all tests, significance level was set to *p* < .050, two-tailed. Group comparisons of demographics were performed using two-sided Welch’s t tests. Given age-related differences in cognitive control and ECM biology, associations were examined separately in younger and older adults. The two age groups were therefore treated as separate families of hypotheses for multiple-testing correction. Within each age group, *p*-values for the associations between serum Bcan levels and the two CFL tasks were adjusted using Holm’s procedure. Additional neuropsychological outcomes were treated as separate exploratory families within each age group (see Table S2).

## Data availability

The data underlying the findings reported in this study, including cognitive flexibility data, covariates, total gray matter volume, and BCAN-related measures, together with the analysis code, will be publicly available in a GitHub repository (https://github.com/margdarna/Bcan_CFL.git).

## Acknowledgments

The authors would like to thank Kathrin Hartung, and Steffi Bachmann for expert technical assistance. We thank Hannah Feldhoff, Larissa Fischer, Lea Knopf, Matthias Raschick, Annika Schult, Jascha Jauch, Karla Reif, Leonie Schenk, Beatrice Guhl and Leonie Kaulke for help with data collection. We are grateful to Kerstin Möhring, Ilona Wiedenhöft, and Claus Tempelmann for assistance with MRI data acquisition and to Matthias Deliano and Renate Blobel-Lüer for assistance with EEG data acquisition. Finally, we would like to express our gratitude to our study participants.

## Funding

The work was supported by the German Research Foundation (DFG; 362321501/RTG 2413 SynAGE to C.I.S. and 425899996/CRC1436 to C.I.S. and B.H.S.), the European Regional Development Fund and the State of Saxony-Anhalt (Research Alliance “Autonomy in Old Age” to B.H.S.), and the BMFTR (01EE2305E to A.R.). The funding agencies had no role in the design or analysis of the study.

## Competing interests

The authors have no conflict of interest, financial or otherwise, to declare.

## Author Contributions

M.D.: acquisition, methodology, analysis, code, data curation, interpretation, visualization, drafting; B.H.S.: concept of the work, funding acquisition, methodology, interpretation, drafting; H.G.B.: acquisition, analysis, methodology, interpretation, visualization, drafting; S.A.: methodology, drafting; G.B.: acquisition, methodology, analysis, drafting; C.I.S.: concept of the work, funding acquisition, methodology, interpretation, visualization, drafting; A.R: concept of the work, funding acquisition, methodology, analysis, interpretation, visualization, drafting. All authors read, reviewed, and approved the submitted manuscript.

## Notes

### Competing Interest Statement

The authors have declared no competing interest.

