## Supplementary_material for "The neural extracellular matrix proteoglycan Brevican links cognitive flexibility and brain structure across human aging"

**Table S1. Demographics of younger and older subjects in both cohorts (N = 411)**

|  | Younger adults | Older adults | Statistics |
| --- | --- | --- | --- |
| N (MRI/EEG) | 191 (79/112) | 220 (128/92) |  |
| Mean age ± SD | 24.35 ± 4.17 | 66.44 ± 7.35 | *t*_(355.39)_ = 72.51, *p* < .001 |
| Sex ratio (m/f) | 73/118 | 93/127 | *Χ*^2^_(1)_ =0.54, *p* = .463 |
| Raw Bcan serum levels [ng/mL] | 3.63 ± 2.04 | 2.10 ± 1.04 | *t*_(272.61)_ = 9.31, *p* < .001 |
| log10 transformed Bcan serum levels | 0.50 ± 0.22 | 0.28 ± 0.20 | *t*_(409)_ = 10.98, *p* < .001 |
| MMSE mean performance ± SD | - | 28.76 ± 1.08  (3 missing) |  |
| BMI | 23.83 ± 3.75  (49 missing) | 25.57 ± 3.39  (18 missing) | *t*_(283.76)_ = 4.42, *p* < .001 |
| Smoking (never/rarely/smoker) | 141/33/16  (1 missing) | 131/65/22  (2 missing) | *Χ*^2^_(2)_ = 9.89, *p* = .007 |
| Sport/physical activity  (inactive/moderate/frequent) | 53/91/46  (1 missing) | 61/121/36  (2 missing) | *Χ*^2^_(2)_ =4.12, *p* = .127 |

**Fig. S1 Number of participants obtained from the two samples (MRI or EEG) and included in the respective analyses.** Numbers reported are after the removal of outliers. The first two rows include the five participants enrolled in both cohorts.

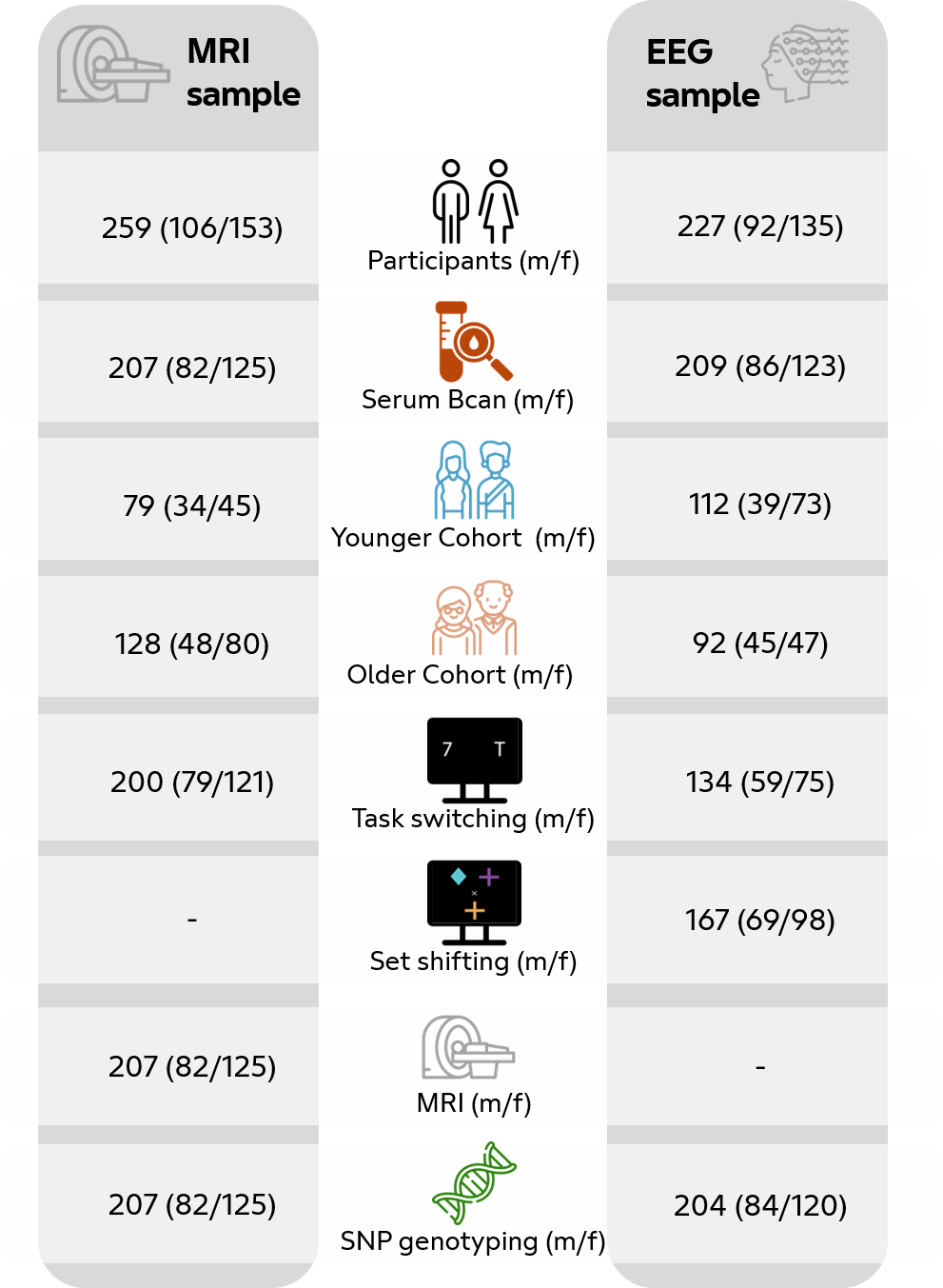

**Table S2. Relationship of variables of the neuropsychological testing battery and Bcan serum levels**

|  |  | **Log_10_(Bcan)** | | **Log_10_(Bcan) with covariates** | |
| --- | --- | --- | --- | --- | --- |
| **Test** | **Variables** | **Young subjects** | **Older subjects** | **Young subjects** | **Older subjects** |
| Verbal Learning and Memory Test (VLMT) | number of correctly named words of: |  |  |  |  |
|  | - repetitions of list A (sum score) | t(132) = 0.99,  r = 0.09,  p = 0.322  p_adj_ = 1.000 | **t(197) = 3.07,**  **r = 0.21,**  **p = 0.002**  **p_adj_ = 0.041** | t(122) = 0.38,  β = 0.93,  p = 0.702  p_adj_ = 1.000 | t(185) = 1.55,  β = 5.35,  p = 0.122  p_adj_ = 1.000 |
|  | - distractor list B | t(131) = 0.81,  r = 0.07,  p = 0.419  p_adj_ = 1.000 | t(197) = 0.92,  r = 0.07,  p = 0.361  p_adj_ = 1.000 | t(121) = 0.06,  β = 0.07,  p = 0.952  p_adj_ = 1.000 | t(185) = -0.25,  β = -0.19,  p = 0.805  p_adj_ = 1.000 |
|  | - recall of list A | t(131) = 0.13,  r = 0.01,  p = 0.895  p_adj_ = 1.000 | **t(196) = 2.36,**  **r = 0.17,**  **p = 0.019**  p_adj_ = 0.285 | t(121) = -0.07,  β = -0.03,  p = 0.944  p_adj_ = 1.000 | t(184) = 1.24,  β = 1.28,  p = 0.216  p_adj_ = 1.000 |
|  | - 30-min delayed recall of list A | t(132) = -0.09,  r = -0.01,  p = 0.929  p_adj_ = 1.000 | **t(196) = 2.05,**  **r = 0.15,**  **p = 0.041**  p_adj_ = 0.537 | t(122) = -0.51,  β = -0.19,  p = 0.613  p_adj_ = 1.000 | t(184) = 0.89,  β = 0.89,  p = 0.377  p_adj_ = 1.000 |
|  | -one-day delayed recall of list A | t(121) = -0.35,  r = -0.03,  p = 0.731  p_adj_ = 1.000 | t(177) = 1.77,  r = 0.13,  p = 0.078  p_adj_ = 0.780 | t(111) = -0.36,  β = -0.23,  p = 0.717  p_adj_ = 1.000 | t(165) = 0.57,  β = 0.74,  p = 0.571  p_adj_ = 1.000 |
| Logical Memory subtest from the WMS | number of story details retrieved at: |  |  |  |  |
|  | - immediate recall | t(135) = 0.45,  r = 0.04,  p = 0.650  p_adj_ = 1.000 | **t(193) = 2.12,**  **r = 0.15,**  **p = 0.035**  p_adj_ = 0.489 | t(125) = -0.37,  β = -1.13,  p = 0.710  p_adj_ = 1.000 | t(182) = 1.64,  β = 3.97,  p = 0.102  p_adj_ = 1.000 |
|  | - 30-min delayed recall | t(135) = 0.86,  r = 0.07,  p = 0.391  p_adj_ = 1.000 | **t(192) = 2.56,**  **r = 0.18,**  **p = 0.011**  p_adj_ = 0.179 | t(125) = 0.02,  β = 0.05,  p = 0.297  p_adj_ = 1.000 | t(181) = 1.87,  β = 4.89,  p = 0.063  p_adj_ = 0.948 |
|  | - one-day delayed recall | t(126) = 1.13,  r = 0.10,  p = 0.260  p_adj_ = 1.000 | **t(183) = 2.05,**  **r = 0.15,**  **p = 0.042**  p_adj_ = 0.537 | t(116) = 0.34,  β = 1.24,  p = 0.732  p_adj_ = 1.000 | t(172) = 1.18,  β = 3.12,  p = 0.241  p_adj_ = 1.000 |

*Table S1 continued on the next page.*

**Table S2 continued**

|  |  | **Log_10_(Bcan)** | | **Log_10_(Bcan) with covariates** | |
| --- | --- | --- | --- | --- | --- |
| **Test** | **Variables** | **Young subjects** | **Older subjects** | **Young subjects** | **Older subjects** |
| Alertness subtest from the TAP | Reaction on the appearance of a cross: |  |  |  |  |
|  | RT in trials with cue tone | t(133) = -0.01,  r = -0.00,  p = 0.990  p_adj_ = 1.000 | t(191) = -0.45,  r = -0.03,  p = 0.654  p_adj_ = 1.000 | t(123) = -0.20,  β = -2.65,  p = 0.840  p_adj_ = 1.000 | t(180) = -0.62,  β = -14.21,  p = 0.535  p_adj_ = 1.000 |
|  | RT in trials without cue tone | t(133) = -0.66,  r = -0.06,  p = 0.508  p_adj_ = 1.000 | t(191) = 0.34,  r = 0.02,  p = 0.733  p_adj_ = 1.000 | t(123) = -1.15,  β = -14.56,  p = 0.253  p_adj_ = 1.000 | t(180) = 0.42,  β = 9.49,  p = 0.678  p_adj_ = 1.000 |
| Flanker task | Incongruent vs. congruent trials: |  |  |  |  |
|  | RT difference | t(135) = -0.63,  r = -0.05,  p = 0.527  p_adj_ = 1.000 | **t(183) = -2.02,**  **r = -0.15,**  **p = 0.045**  p_adj_ = 0.537 | t(125) = -1.44,  β = -31.21,  p = 0.152  p_adj_ = 1.000 | **t(172) = -2.20,**  **β = -110.42,**  **p = 0.029**  p_adj_ = 0.493 |
| N-back task | Response on reoccurring letters: |  |  |  |  |
|  | 1-back RT | t(134) = 0.34,  r = 0.03,  p = 0.731  p_adj_ = 1.000 | t(186) = -1.01,  r = -0.07,  p = 0.313  p_adj_ = 1.000 | t(124) = 0.34,  β = 9.02,  p = 0.735  p_adj_ = 1.000 | t(175) = --0.55,  β = -19.61,  p = 0.586  p_adj_ = 1.000 |
|  | 2-back RT | t(134) = -0.80,  r = -0.07,  p = 0.423  p_adj_ = 1.000 | t(184) = -1.22,  r = -0.09,  p = 0.223  p_adj_ = 1.000 | t(124) = -0.97,  β = -38.20,  p = 0.334  p_adj_ = 1.000 | **t(173) = -2.05,**  **β = -86.49,**  **p = 0.042**  p_adj_ = 0.667 |
|  | 3-back RT 2-back corrected hit rate | t(134) = -1.40,  r = -0.12,  p = 0.164  p_adj_ = 1.000 | t(184) = 0.75,  r = 0.05,  p = 0.456  p_adj_ = 1.000 | t(124) = -1.24,  β = -61.11,  p = 0.219  p_adj_ = 1.000 | t(173) = 0.94,  β = 59.10,  p = 0.347  p_adj_ = 1.000 |
|  | 1-back d-prime | t(134) = -0.48,  r = -0.04,  p = 0.630  p_adj_ = 1.000 | t(186) = 0.53,  r = 0.04,  p = 0.596  p_adj_ = 1.000 | t(124) = -0.74,  β = -0.11,  p = 0.461  p_adj_ = 1.000 | t(175) = 0.25,  β = 0.10,  p = 0.800  p_adj_ = 1.000 |
|  | 2-back d-prime | t(134) = 0.75,  r = 0.07,  p = 0.452  p_adj_ = 1.000 | t(186) = 0.12,  r = 0.01,  p = 0.902  p_adj_ = 1.000 | t(124) = 0.37,  β = 0.14,  p = 0.714  p_adj_ = 1.000 | t(175) = 0.21,  β = 0.06,  p = 0.835  p_adj_ = 1.000 |
|  | 3-back d-prime | t(134) = 0.98,  r = 0.08,  p = 0.328  p_adj_ = 1.000 | t(186) = -0.51,  r = 0.04,  p = 0.610  p_adj_ = 1.000 | t(124) = 0.99,  β = 0.33,  p = 0.324  p_adj_ = 1.000 | t(175) = -0.58,  β = -0.13,  p = 0.563  p_adj_ = 1.000 |

*p_adj_ values are corrected for multiple comparisons with Bonferroni-Holm. SE: Standard Error, covariates include Cohort (MRI vs. EEG), age, sex, BMI, smoking and sport habits*

**Table S2. Coordinates used to generate the probabilistic ROI in the dACC**

| **X** | **Y** | **Z** | **Coordinate System** | **Source** |
| --- | --- | --- | --- | --- |
| -2 | 12 | 48 | TAL | Bush et al., 2002 |
| 6 | 4 | 46 | TAL | Bush et al., 2002 |
| -2 | 23 | 20 | TAL | Bush et al., 2002 |
| 6 | 21 | 42 | MNI | Daniel & Pollmann, 2010 |
| -2 | 20 | 36 | TAL | Engelmann, 2009 |
| 4 | 21 | 36 | TAL | Engelmann, 2009 |
| 4 | 14 | 32 | TAL | Knutson et al., 2000 |
| 1 | 21 | 30 | TAL | Knutson et al., 2001 |
| 0 | 6 | 36 | TAL | Knutson et al., 2001 |
| 1 | 18 | 30 | TAL | Knutson et al., 2001 |
| 0 | -10 | 40 | TAL | Knutson et al., 2001 |
| -3 | 21 | 42 | MNI | O’Doherty et al., 2003 |
| -3 | 21 | 39 | MNI | O’Doherty et al., 2003 |
| 3 | 33 | 36 | MNI | O’Doherty et al., 2003 |
| 6 | 27 | 33 | MNI | O’Doherty et al., 2003 |
| 9 | 21 | 39 | MNI | O’Doherty et al., 2003 |
| 12 | 0 | 45 | MNI | O’Doherty et al., 2003 |
| 8 | 8 | 38 | TAL | Padmala & Pessoa, 2011 |
| -8 | 7 | 39 | TAL | Padmala & Pessoa, 2011 |
| 6 | 8 | 39 | TAL | Padmala & Pessoa, 2011 |
| -14 | 20 | 32 | MNI | Stoppel et al., 2011 |
| 10 | 22 | 34 | MNI | Stoppel et al., 2011 |
| 8 | 14 | 50 | MNI | Stoppel et al., 2011 |
| 6 | 40 | 28 | MNI | Stoppel et al., 2011 |
| 45 | 9 | -3 | TAL | Wittmann et al., 2005 |
| -3 | 36 | 18 | TAL | Wittmann et al., 2008 |
| -12 | 42 | 9 | MNI | Wrase et al., 2007 |
| 6 | 33 | 9 | MNI | Wrase et al., 2007 |
| 12 | 32 | -5 | MNI | Zweynert, 2011 |

*MNI = Montreal Neurological Institute; TAL = Talairach space*

**Fig. S2 Probabilistic ROI used for statistical inference in the dACC.**

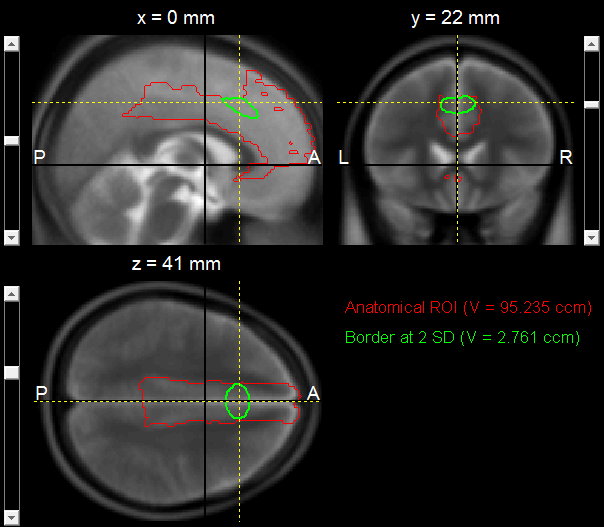

**Electroencephalography**

We recorded EEG at 1000 Hz sampling rate with BrainVision Recorder (Brain Products GmbH, Gilching, Germany) during the IDED paradigm and preprocessed the data as described earlier (Darna et al., 2026). To explore a potential association of lectican serum levels with theta power during set-shifting, we performed a cluster-based permutation analysis as described in (Maris & Oostenveld (2007). Briefly, a linear mixed-effects model was fitted on each electrode, with theta power as dependent variable, and condition, Bcan serum levels and their interaction as fixed effects, as well as random intercepts reflecting the individual subjects. We then extracted F-values of the fixed effects for each individual electrode and selected all electrodes whose F-value exceeded the critical F value corresponding to a cluster forming threshold of α = .050. These electrodes were clustered based on spatial adjacency, and a cluster-level statistic was estimated as the sum of the F-values across all electrodes within a cluster. Following that, a null distribution of the maximum cluster statistic was generated from 1,000 permutations in which serum levels were randomly reassigned across participants while preserving the within-subject observations. We then calculated the cluster-level *p-*value as the proportion of permutations in which the maximum cluster statistic was greater or equal to the observed cluster statistic. We found no significant serum level association to theta power in the IDED.

**Fig. S3 Brevican expression levels across brain regions.** Data and graphics extracted and adapted from <https://www.gtexportal.org/home/gene/BCAN> . TPM = Transcripts per Million.

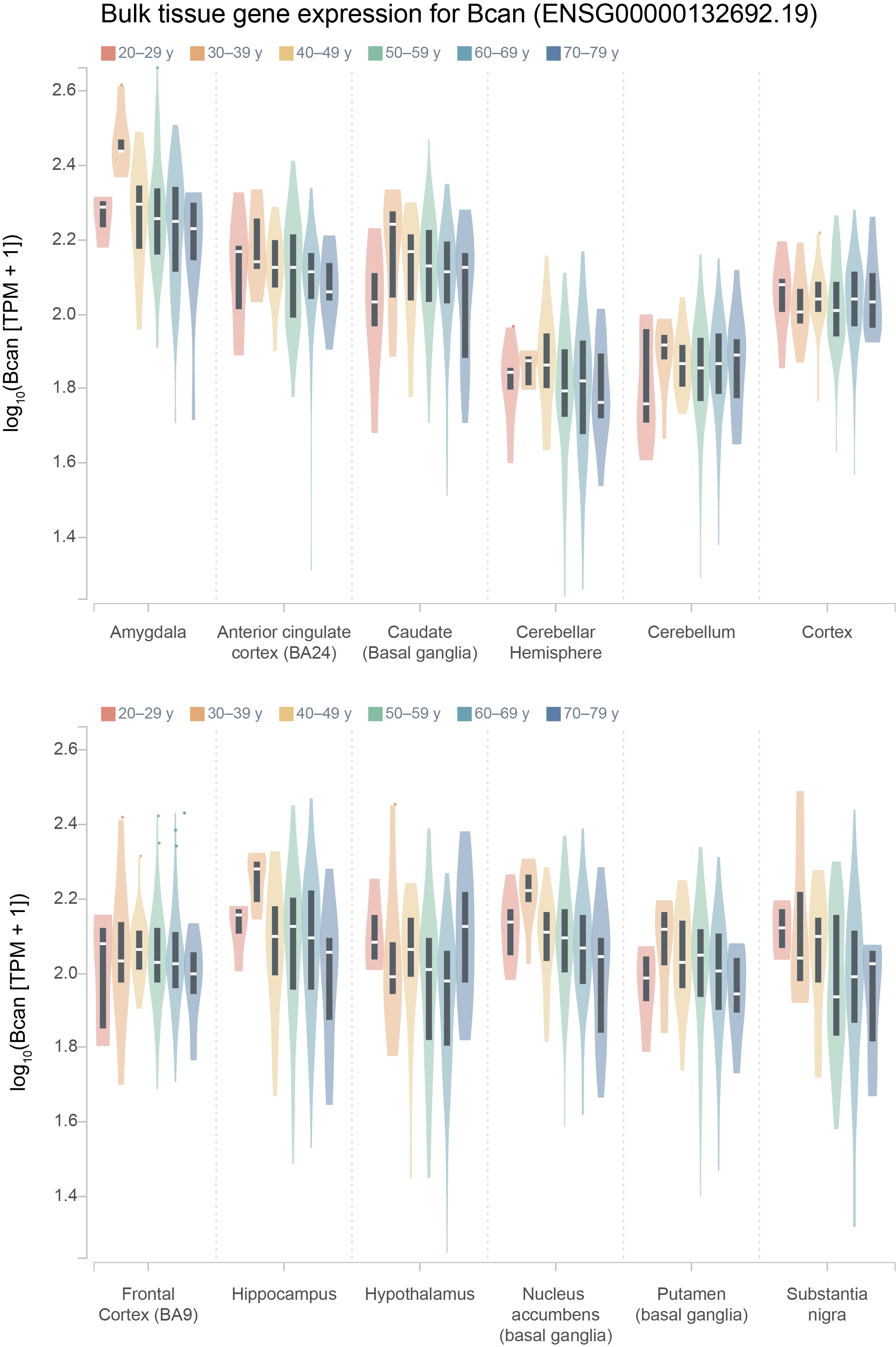
